# Generation of RuBisCO enzymes with nature-level activity using fine-tuned ProtGPT2

**DOI:** 10.64898/2026.12.22.776181

**Authors:** Alexander E. Braun, Noam Prywes, Birte Höcker

## Abstract

Protein language models can generate active enzymes for small, single-domain folds. Whether they can produce large, oligomeric enzymes with complex catalytic cycles is unclear. We addressed this by targeting RuBisCO, a central enzyme in the Calvin cycle. ProtGPT2 was fine-tuned on bacterial form II RuBisCO sequences and used to generate more than 1.7 million candidates, which were reduced to five by successive filtering on criteria relating to sequence, structure, and complex formation. Three of these expressed solubly and were catalytically active. Two reached apparent turnover numbers comparable to *R. rubrum* RuBisCO, and all three complemented the RuBisCO-dependent *E*.*coli* strain *Δrpi*. The crystal structure of the most active design shows the expected fold as an antiparallel dimer and superimposes on the predicted design model with 0.4Å RMSD. Thus, a compact protein language model can recapitulate a complex carboxylase, yielding functional starting points for directed evolution of RuBisCO and a basis for dissecting sequence determinants of its function.

## Introduction

CO_2_ fixation remains a fundamental challenge for society. The enzyme Ribulose-1,5-bisphosphate carboxylase/oxygenase (RuBisCO), which controls the entry of carbon into the biosphere, provides a central target for bioengineering. It assimilates about 150 gigatons of carbon from atmospheric CO_2_ into biomass each year (Lai *et al*., 2024), which has helped buffer atmospheric composition over geological timescales (Prywes *et al*., 2023). Despite its critical role, RuBisCO is not an efficient catalyst (de Pins *et al*., 2025). Carboxylase turnover is slow and the enzyme fails to exclude O_2_ so that a substantial fraction of its turnover is committed to oxygenation instead (Erb and Zarzycki, 2018). This is commonly attributed to RuBisCO arising ~3 billion years ago when the atmosphere was richer in CO_2_ and lower in oxygen (Erb and Zarzycki, 2018; Prywes *et al*., 2023). It has been debated why evolution did not resolve this issue, highlighting possible trade-offs intrinsic to the catalytic mechanism as well as limitations in sequence space accessibility (Flamholz *et al*., 2019; Bouvier *et al*., 2021).

Reaching new sequence space has remained difficult with established methods such as directed evolution and rational design (Huang, Boyken and Baker, 2016). Computational protein design has meanwhile advanced from scaffold generation to functional catalysis (Huang *et al*., 2016; Ai *et al*., 2026; Beck *et al*., 2026; Yang *et al*., 2026). In parallel, protein language models (pLMs) trained on natural sequences generate active enzymes far from the training set (Madani *et al*., 2023; Lambert *et al*., 2026). For example, triosephosphate isomerase (TIM) enzymes could be generated with nature-like catalytic efficiencies but sequence identities as low as 35% to the nearest natural TIM (Romero-Romero *et al*., 2024). Thus, pLMs appear well suited to problems where sequence space accessibility is the obstacle.

RuBisCO is nevertheless a demanding target due to its size, oligomeric state, limited mutational robustness, and its complex catalytic reaction, which includes carbamylation of the active site lysine and subsequent magnesium coordination (Prywes *et al*., 2023). Machine learning has so far been applied to RuBisCO mainly to predict kinetics from sequence (Iqbal, Lisitsa and Kapralov, 2023) or to guide library design of few substitutions (McDonald *et al*., 2026). A first attempt at generative RuBisCO design has recently been reported, using a fine-tuned ProGen-2 together with an ESM-2 discriminator (Kehl, Chu, *et al*., 2026). Here, we present RuBisCO designs generated with ProtGPT2 (Ferruz, Schmidt and Höcker, 2022), a decoder-only transformer trained on UniRef50, fine-tuned on form II sequences. The generated sequences reflect the diversity of natural form II RuBisCO while sampling the periphery of its sequence space.

Characterization of five resulting proteins alongside *R*.*rubrum* RuBisCO identified three active designs, two with kinetic parameters in the range of natural form II enzymes and three which were able to complement the growth of a RuBisCO dependent *E*.*coli* strain (Prywes *et al*., 2025). These enzymes allow determinants of RuBisCO function to be probed and can serve as new starting points for protein evolution campaigns (Figure 1A).

**Figure 1.**
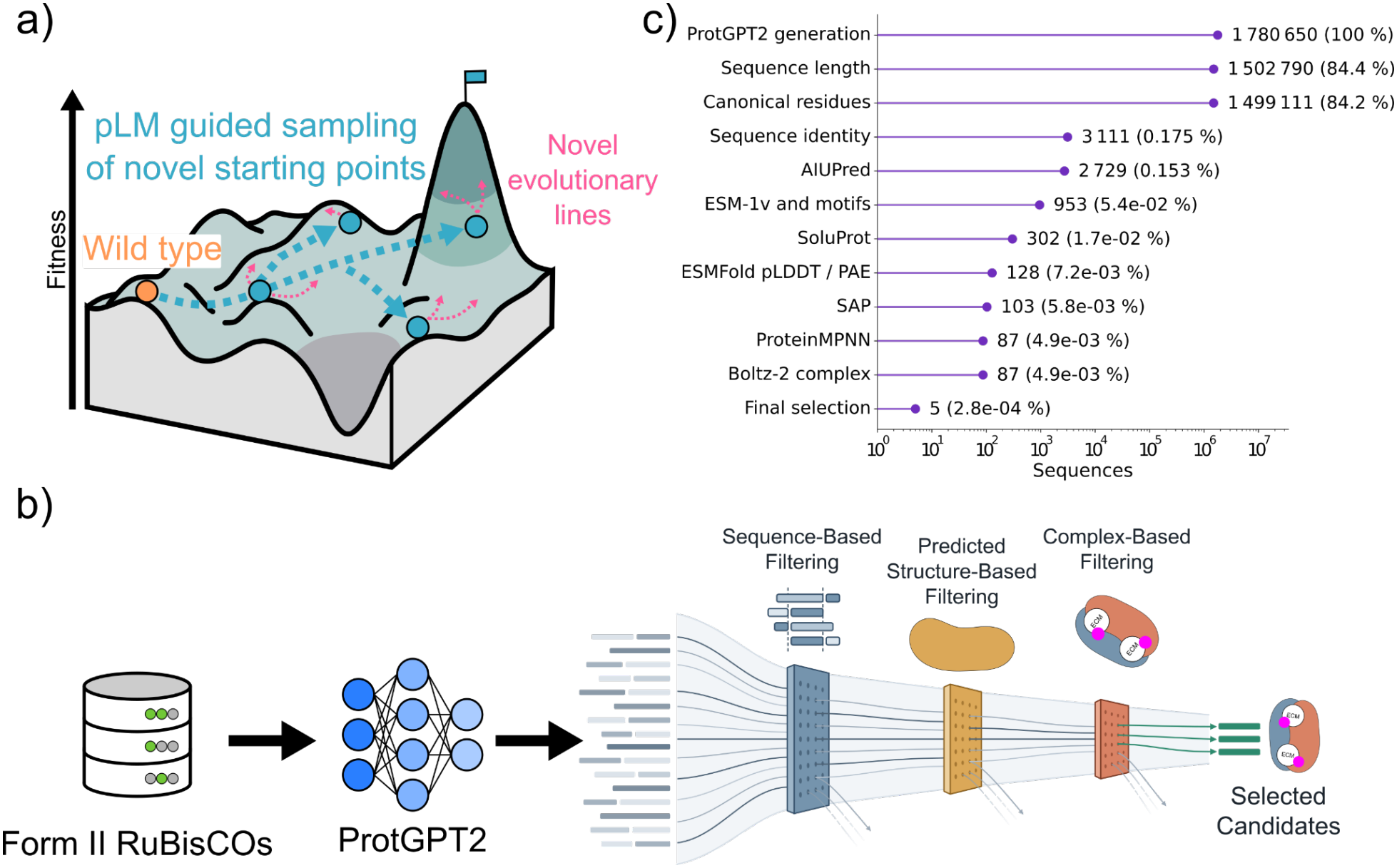
Generation and filtering of novel RuBisCO sequences using ProtGPT2. a) The concept of pLM guided sampling of a fitness landscape to generate new and diverse starting points for future exploration by directed evolution and rational design. b) Computational pipeline. c) Number of designs after each filtering step.

## Results and Discussion

### Generation and filtering of artificial form II RuBisCO sequences

ProtGPT2 was fine-tuned with bacterial form II RuBisCO sequences mined from the NR database. Form II was selected for multiple reasons. First, it is encoded by a single gene. The enzyme forms an antiparallel dimer (Hayer-Hartl, 2017), in some cases assembling into higher-order oligomers such as hexamers(Kehl, Taylor-Kearney, *et al*., 2026), and does not require dedicated assembly chaperones as form I(Aigner *et al*., 2017). Second, form II shares its catalytic core with all other RuBisCO forms, namely an N-terminal α/β-domain and a C-terminal (βα)_8_-barrel with the dimer as the common functional unit, so that determinants identified here relate to RuBisCO catalysis more generally (Andersson and Backlund, 2008). Third, deep mutational scans of bacterial enzymes provide fitness landscapes for calibration, as well as an established RuBisCO-dependent *E*.*coli* selection system (Prywes *et al*., 2025; Hoffmann *et al*., 2026).

With the fine-tuned model, 1,780,650 sequences were generated and filtered in successive steps to identify candidates for experimental testing (Figure 1b). First, sequences outside a length window of 450-470 residues or containing ambiguous or non-canonical amino acids, were removed yielding 1,499,111 sequences. Next, sequences with more than 80% identity to the nearest natural form II sequence in the NR database February 2024 (Sayers *et al*., 2025) were discarded to enable focus on more diverse sequences leaving a strongly reduced set of 3,111 candidates (Figure S1). Interestingly, the proximity of the generated sequences to the closest natural homologue follows the trend of the diversity between the natural form II RuBisCOs. Finally sequences were filtered based on predicted disorder (AIUPred) (Erdős and Dosztányi, 2024), ESM-1v log-likelihood score (Meier *et al*., 2021; Johnson *et al*., 2025), predicted solubility (SoluProt) (Hon *et al*., 2021), and ESMFold structure prediction quality (Lin *et al*., 2023) keeping 103 sequences. Each structure-sequence pair was scored with ProteinMPNN (Dauparas *et al*., 2022) and complexes were modelled with Boltz-2 (Passaro *et al*., 2025) leaving 87 sequences. Boltz-2 affinity prediction for the transition state analogue was used to rank the candidates and the five best performing ones, named RuBiForge, were selected for experimental testing. Their sequence identity against closest natural sequences in the NR database May 2026 is between 83 and 85%.

### Generated RuBiForge designs show nature-like function

All five RuBiForge constructs were expressed in *E*.*coli* BL21. Three designs were found in the soluble fraction of the cell extract and could be purified via affinity chromatography. Here we observed a trend with RuBiForge05 yielding higher amounts of soluble protein than RuBiForge02 and RuBiForge04. Catalytic parameters were determined in a coupled assay via CABP active site-titrations (Davidi *et al*., 2020; Prywes *et al*., 2025). CABP binds solely to catalytically viable active sites enabling removal of misfolded, non-activated, or inhibited enzymes (Pierce, Tolbert and Barker, 1980; Davidi *et al*., 2020). Carboxylation was followed spectrophotometrically as NADH oxidation at 30 °C and 5% CO_2_ (Figure S3). The apparent *k*_cat_ resulted from normalization of v_max_ at 0 nM CABP with the concentration of viable active sites (Figure 2a,b).

**Figure 2.**
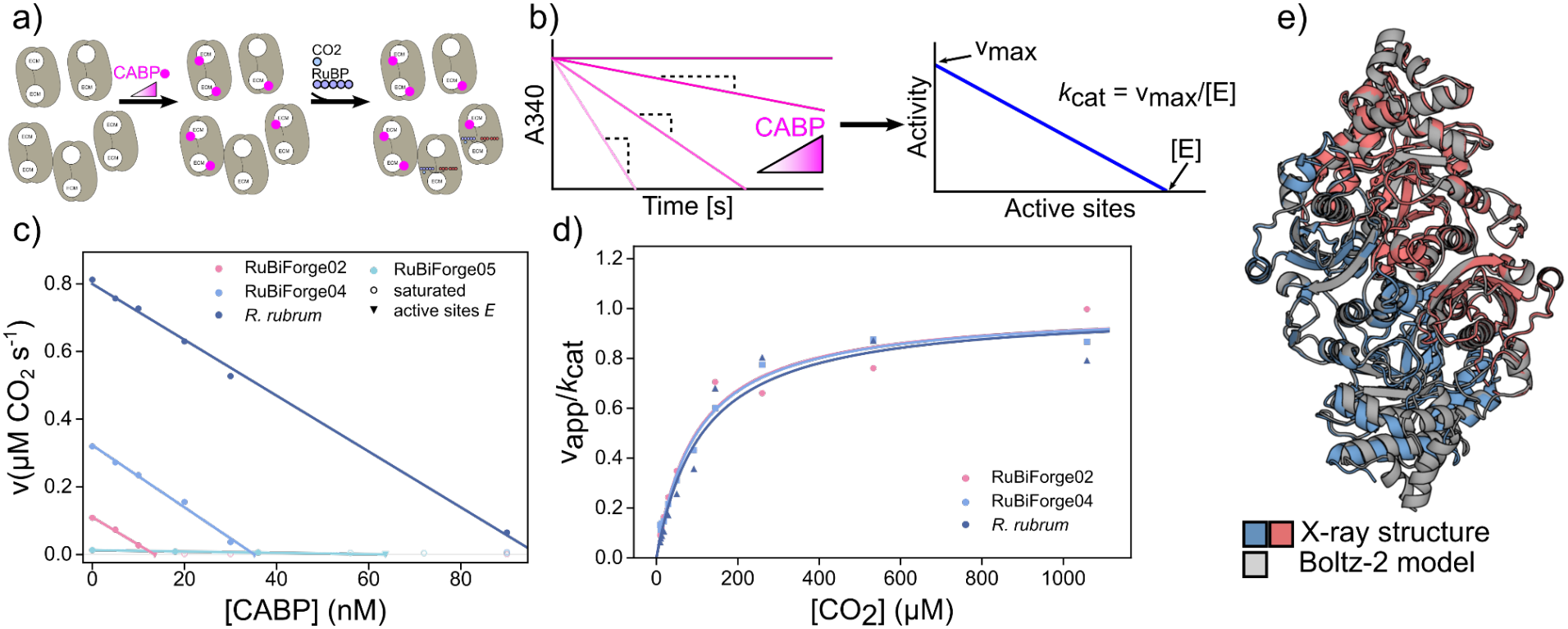
Catalytic activity of RuBiForge constructs. a) CABP titration of RuBisCOs. Only catalytically competent active sites are irreversibly inhibited by the inhibitor CABP. b) By titrating the inhibitor and measuring the activity at each point, the real catalytic turnover k_cat_ can be determined. Here the y-intercept is the apparent v_max_ and the x-intercept is the concentration of viable active sites. c) CABP titration of RuBiForge constructs. RuBiForge02 and 04 show activity in the range of the form II model RuBisCO from the organism Rhodospirillum rubrum. RuBiForge05 is active but catalyzes the CO_2_ fixation reaction with a fraction of the speed of the other viable RuBiForge constructs. d) CO_2_ titration of RuBiForge constructs. RuBiForge02 and 04 possess a K_M_-value for CO_2_ in the range of the natural model form II RuBisCO from *R*.*rubrum*. e) Superposition of Boltz-2 prediction of RuBiForge04 with its crystal structure at 3.1Å resolution.

All three purified RuBiForge constructs show activity, but differ in their catalytic rates (Figure 2c, Table 1). For RuBiForge02 and RuBiForge04 we determined a *k*_cat_^app^ of 8.15 s^−1^ and 9.18 s^−1^, respectively, that correspond well to the one we measured for *R*.*rubrum* RuBisCO (*k*_cat_^app^=8.25 s^−1^). The turnover of RuBiForge05 was determined to be forty-fold lower with a *k*_cat_^app^=0.20 s^−1^. While all solubly expressed designs yielded active enzymes with turnover rates in the range of natural form II RuBisCOs, they differed strongly in the percentage of viable active enzyme per expressed protein (Table 1). This difference explains varying behavior in complementation assays with the RuBisCO-dependent *E*.*coli* strain *Δrpi* (Prywes *et al*., 2025). In these qualitative assays we observe that all three RuBiForge constructs are able to complement the deletion strain albeit with varying efficiency (Figure S5). Here, complementation with RuBiForge02 results in the shortest lag-phase after *R*.*rubrum* RuBisCO, followed by RuBiForge04. The difference in growth of RuBiForge02 and 04 despite their similar *k*_cat_^app^ is likely due to the amount of solubly expressed protein, which is higher for RuBiForge02 than for RuBiForge04. Overall, the growth response to the RuBisCO-mediated metabolic shunt is dependent on activity, solubility, and cytotoxicity of the utilized construct. RuBiForge05 is not as active as the other RuBisCO constructs, which results in much slower growth. The active-site lysine mutant of *R*.*rubrum* RuBisCO (K191A) as negative control resulted in no growth at all over prolonged time scales, emphasizing the suitability of the deletion strain to determine viable RuBisCOs even with low activity.

**Table 1:** RuBiForge designs show *in vitro* activities comparable to *R.rubrum* RuBisCO. Apparent *k*_cat_ is listed together with active site concentrations from CABP titrations compared to enzyme concentrations used in the assay, from which percentage of active enzyme is determined.

|  | *k*<sub>cat</sub><sup>app</sup> (s<sup>-1</sup>) | active site conc.(nM) | enzyme conc. (nM) | active enzyme (%) |
|---|---|---|---|---|
| *R.rubrum* RuBisCO | 8.25 ± 0.21 | 96.9 | 200 | 48 |
| RuBiForge02 | 8.15 ± 0.62 | 13.5 | 400 | 3 |
| RuBiForge04 | 9.18 ± 0.49 | 35.2 | 200 | 18 |
| RuBiForge05 | 0.20 ± 0.02 | 63.6 | 6400 | 1 |

Further, RuBiForge02 and RuBiForge04 show a similar K_M_ for CO_2_ as *R*.*rubrum* RuBisCO (Figure 2, Figure S4). Since the assay was performed with addition of NaHCO_3_ and atmospheric oxygen the resulting K_M,CO2_ is to be handled with care: CO_2_ (aq) concentrations are calculated via the Henderson-Hasselbalch equation resulting in a strong dependence on the correct pH at the assay temperature and the ionic strength of the assay mixture due to change in pK_a_ of HCO_3_^−^. Small deviations in the pH at assay temperature result in drastic differences of the true CO_2_ (aq) concentration and might shift the K_M,CO2_^app^. Nevertheless, under equal conditions, RuBiForge02 and RuBiForge04 respond to the NaHCO_3_ additions with Michaelis-Menten curves similar to *R*.*rubrum* RuBisCO. No CO_2_ titration curve was measured for RuBiForge05 due to its low activity resulting in insufficient signal.

The most active design RuBiForge04 was crystallized and the structure determined at 3.1Å resolution. It shows the expected protein fold with two chains forming an antiparallel dimer and three of these assembling into a hexamer in the asymmetric unit. The structure superposes well with the Boltz-2 prediction of RuBiForge04 with an RMSD of 0.4 Å over 896 of 918 Cα atoms.

### RuBiForge designs sample sparsely populated regions of form II sequence space

The sequence diversity of form II RuBisCOs is mostly above 80 % towards each other (Figure S1). Within this sequence space, the RuBiForge constructs are found on the outer edges when positioned in a sequence similarity network with form II RuBisCOs. This correlates with their sequence identity between 83 and 85 % to the closest natural homolog of form II (Figure 3a). Their positioning is further illustrated in a two-dimensional representation of their ESM2 mean sequence representation via UMAP (Figure 3b). The pLM representation of a protein can be dependent on a multitude of factors such as evolutionary origin, catalytic activity, solubility, folding, as well as sequence characteristics like hydrophobicity, and others. Reducing the ESM representation from 2,560 dimensions to two via UMAP allows us to visualize the relation of proteins within this high-dimensional space. Here, the RuBiForge constructs are positioned within the sequence similarity network on the outer rim of the populations corresponding to their artificial origin. In the UMAP representation we observe the three active RuBiForge designs to be part of one population together with *C. sphaeroides* and *R. palustris* with the two most active being positioned in proximity of each other.

**Figure 3.**
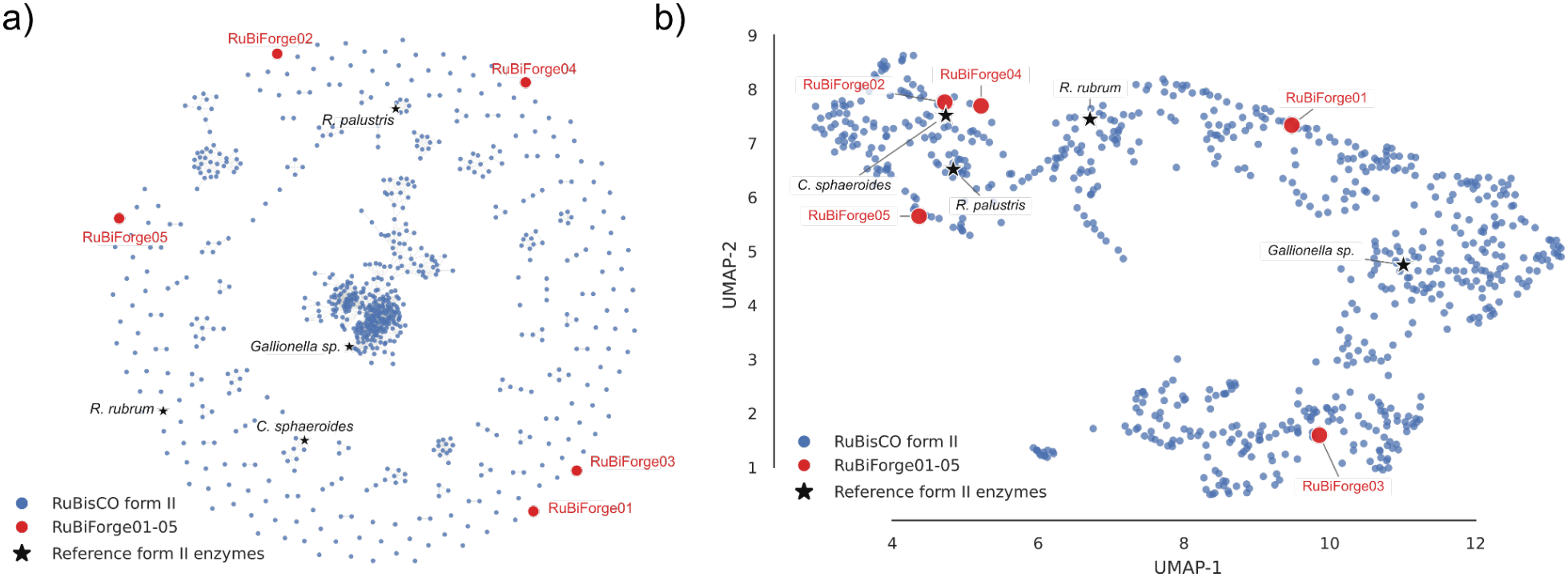
Position of novel RuBiForge sequences in the form II sequence space. a) Sequence similarity network of natural form II RuBisCOs and RuBiForge constructs. The RuBiForge constructs are situated on the outer edge of the sequence similarity network. Based on an all-vs-all alignment, edges were drawn between the nodes when the sequence identity between two RuBisCOs was > 90 %. b) ESM2 mean-sequence representation of natural form II RuBisCOs and RuBiForge constructs projected onto two dimensions via UMAP. Here, the RuBiForge constructs are also positioned on the outer edge of the high-dimensional form II protein space. Natural reference RuBisCOs including the one from *R. rubrum* used as a comparison in this study and the one from *Gallionella sp*., which is one of the fastest RuBisCOs, are marked by a star.

## Conclusion

Fine-tuning ProtGPT2 on bacterial form II sequences combined with computational filtering yielded artificial RuBisCO enzymes that are catalytically active and adopt the expected fold, with the crystal structure of RuBiForge04 closely matching its predicted model. Of the five experimentally tested designs, three expressed solubly and were active. Two of the designs carboxylate at rates comparable to *R*.*rubrum* RuBisCO, although the fraction of catalytically viable active sites per expressed protein appears consistently lower than for the natural enzyme. All three complement the RuBisCO-dependent *Δrpi E*.*coli* strain, thereby establishing that the designs are functional in a cellular context and not only *in vitro*. Further, the newly generated sequences populate the periphery of the natural form II sequence space.

These results were obtained with the compact, openly available protein language model ProtGPT2, which was among the first autoregressive pLMs capable of *de novo* sequence generation and was developed and validated for expanding natural families into sparsely populated regions of sequence space (Ferruz, Schmidt and Höcker, 2022). Recapitulating a large, oligomeric enzyme such as RuBisCO therefore does not appear to require model scale beyond what can be fine-tuned on commodity hardware, but rather careful curation of the fine-tuning set and filtering of the generated sequences. Form II RuBisCOs are sparse, which limits the data available for fine-tuning. As metagenomic sequencing continues to expand this repertoire, it should allow generation further from natural sequences. Even with the current data, the designs presented here, together with the *Δrpi* system as a selection for pLM-generated RuBisCOs, show that language models can recapitulate complex, multimeric enzymes. These may provide new starting points for directed evolution and form a basis for dissecting determinants of RuBisCO function in the future.

## Materials and Methods

### Form II sequence mining

Form II RuBisCO sequences were extracted from the non-redundant protein database (February 2024) by homology search using MMSeqs2 (Steinegger and Söding, 2017) and the sequences of *Rhodospirillum rubrum* and *Acidithiobacillus ferrooxidans* RuBisCO. Resulting sequences were filtered for a length between 400 and 500 amino acids, as well as the key words: “family”, “form I”, “vector”, “artificial”, “synthetic”, “3-oxo-isoapionate-4-phosphate”, “2,3-diketo-5-methylthiopentyl-1-phosphate”, “partial”, “RuBisCO-like” in the NCBI titles. Resulting sequences were used as a query for a new MMseqs2 search against the NR database. Hits were filtered again accordingly. The final sequence dataset was confirmed via HMM profile search using the HMMER software suite (Eddy, 2011). The profile was built from 24 form II sequences (gene name: cbbM) from the swissprot database (Bairoch and Apweiler, 2000; Boutet *et al*., 2016).

### Sequence generation, analysis, and filtering

The pre-trained ProtGPT2 model (Ferruz, Schmidt and Höcker, 2022) was fine-tuned with 708 natural form II RuBisCO sequences for 100 epochs using a training/validation split of 80/20 and a learning rate of 0.8×10^−5^. The best checkpoint according to evaluation loss (checkpoint 5700/9200) was utilized for sequence generation. Resulting sequences were filtered for a length between 450 and 470 amino acids and sequences containing ambiguous or non-canonical amino acids were removed. Sequence identity to natural proteins was determined by MMseqs search against the non-redundant (NR) protein database (Sayers *et al*., 2025) from February 2024. Sequences with an identity of more than 80 % to the best hit were removed. Note: Since the MMseqs2 compiled 2024 NR database was utilized, identities against the current NR database (December 2026) will differ.

Next, passing sequences were filtered with AIUPred (Erdős and Dosztányi, 2024) to display less than 5 % predicted disordered regions. Further filtering was conducted using the ESM-1v log-likelihood score (Meier *et al*., 2021; Johnson *et al*., 2025) and SoluProt solubility prediction (Hon *et al*., 2021). For both filtering steps, constructs passed if they performed better than the median value of the natural form II dataset for each filtering tool, respectively.

Monomers of the remaining sequences were modeled with ESMFold (Lin *et al*., 2023). Prediction quality was assessed based on pLDDT and average PAE values. Predicted structures were utilized to calculate the sequence length normalized spatial aggregation propensity using the Rosetta software suite (Chennamsetty *et al*., 2009; Voynov *et al*., 2009; Leaver-Fay *et al*., 2011). Further, each structure-sequence pair was scored with ProteinMPNN in --score-only mode (Dauparas *et al*., 2022). Sequences performing worse than scored natural form II sequences were excluded. Final sequences were predicted as dimers alongside Ribulose-1,5-bisphosphate (RuBP), Mg2+, and CO2 using Boltz-2 (Passaro *et al*., 2025) utilizing MSAs generated using the colabfold-search command of the ColabFold toolkit (Mirdita *et al*., 2022). Since all quality parameters were equal or better than natural sequences, the constructs were modelled as dimers with RuBP, Mg2+, CO2, and the carbamoylated active-site lysine in one active site and Mg2+ and the carboxylation intermediate-analogue 2-carboxyarabinitol-1,5-bisphosphate (CABP) in the other active site. Affinity prediction with Boltz-2 was performed for the transition state analogue and final constructs were ranked according to the affinity binary. The five best performing constructs with a sequence identity lower than 85 % to the closest natural homolog (NR database May 2026) were selected for experimental characterization

### Placement in form II sequence space

Mean per-sequence representation of natural form II RuBisCOs and the selected RuBiForge constructs were extracted from layer 36 of esm2_t36_3B_UR50D (Lin *et al*., 2023). The resulting 2560-dimensional vectors were projected to two dimensions with UMAP (cosine metrics, no prior PCA, n_neighbors = 25, min_dist = 0.15).

For sequence similarity networks an all-vs-all search over the natural form II RuBisCOs and the five RuBiForge constructs was conducted with MMSeqs2. Reciprocal hits were reduced to one edge per sequence pair. Sequences represented as notes were connected via edges when a sequence identity of at least 90 % was given. Each component was laid out separately by Kamada-Kawai stress minimization (NetworkX (Kamada and Kawai, 1989; Hagberg, Schult and Swart, 2008)) with edge lengths of 1-identity.

### Depiction of protein structures

Protein structures were depicted using OpenSource Pymol, Schrödinger, LLC.

### Reagents and constructs

Analytical-grade chemicals were used for all experiments. Water was distilled and deionized. All RuBiForge sequences were obtained from GenScript cloned into pET28a with an N-terminal 14-His-tag followed by a bdSUMO site (Frey and Görlich, 2014). Coupling enzymes and substrates for the activity assay were ordered from Sigma Aldrich.

### Protein overexpression and purification

LB-media pre-cultures supplemented with 50 µg/mL kanamycin were inoculated with a single colony of each construct in *E*.*coli* BL21(DE3). 0.5 L of LB-media expression cultures were inoculated 1:100 and grown at 37 °C until an OD_600_ of 0.6 - 1.0, when overexpression was induced with 0.5 mM IPTG. Cells were harvested after 18-20 hours of expression at 18 °C. Pellets were resuspended in 50 mM Tris-HCl pH 8.0, 400 mM NaCl, 20 mM imidazole, and 0.03 % Triton-X100 (Lysis Buffer) and lysed via homogenization. Lysates were centrifuged at 18,000 g for 30 minutes at 4 °C. 0.5 mL of settled Ni-NTA bead material (Cytiva) were added to each lysate and equilibrated for one hour. Beads were pelletized at 2000 g for three minutes and washed twice with 50 mM Tris pH 8.0, 400 mM NaCl, and 150 mM imidazole. Afterwards the proteins were washed with 50 mM Tris pH 8.0, 200 mM NaCl, and 10 % glycerol thrice and ~1:1000 bdSENP was added for incubation overnight at 4 °C. Proteins were eluted by transferring the supernatant to empty spin columns (Zymo), and centrifugation at 2000 g for 1 minute. Proteins were stored at 4 °C until further use in the activity assays.

### *In vitro* enzymatic assay

Catalytic turnover rates were determined via CABP active site-titrations according to (Davidi *et al*., 2020; Prywes *et al*., 2025) at 30 °C, 5 % CO_2_ and addition of 50 mM NaHCO_3_. In short: The conversion of RuBP to two molecules of 3-phosphoglycerate (3-PGA) by RuBisCO is followed spectrophotometrically by phosphorylating 3-PGA to 1,3-bisphosphoglycerate (1,3-BPG) while maintaining constant ATP levels via phosphocreatine and phosphocreatine kinase-based ATP-recycling. 1,3-BPG is reduced to glyceraldehyde-3-phosphate (GAP) while simultaneously oxidizing NADH to NAD^+^ via the GAP dehydrogenase (GAPDH). The reaction is started with addition of 0.5 mM RuBP. The loss of absorbance at 340 nm resulting from the conversion of NADH to NAD^+^ is monitored. Quantification of the NADH concentration at each time point is performed by utilizing a calibration curve with known NADH concentrations (Figure S2). By adding varying concentrations of CABP, a 1:1 stoichiometric inhibitor that only binds to viable active sites, the *k*_cat_ of the RuBisCO constructs is determined. Linear regressions are fitted to the initial rates at each CABP concentration using at least five points and an R^2^ > 0.99. Slopes corresponding to the initial velocities are plotted against the utilized CABP concentrations respecting an NADH depletion to RuBP carboxylation ratio of 2:1. Linear regression results in the x-intercept displaying the number of viable active-sites, while the y-intercept results in the catalytic velocity at 0 nM CABP..Apparent *k*_cat_ results from the quotient of catalytic velocity without inhibitor and the number of viable active sites. RuBisCO concentrations were selected with respect to clear signals in the assay. For *R*.*rubrum* and RuBiForge04 200 nM, for RuBiForge02 400 nM, and for RuBiForge05 6400 nM of protein were utilized. The percentage of viable sites was calculated by dividing the x-intercept of the CABP titration by the used protein concentration.

CO_2_ titrations were performed by pre-activating the proteins with 20 mM MgCl_2_ and 5 mM NaHCO_3_ for 30 minutes at 30 °C in storage buffer. Apparent CO_2_ concentrations were set by utilizing NaHCO_3_ concentrations according to the Henderson-Hasselbalch equation and a pK_a_ of 6.25 (Schulz *et al*., 2022) for HCO_3_^−^ at 30 °C. Due to small differences in pH and ionic strength resulting in deviations of calculated CO_2_ concentrations, apparent values are reported and the Michaelis-Menten kinetics are shown in comparison to *R*.*rubrum*.

### Complementation of *Δrpi* strain

The RuBisCO dependent *E*.*coli* strain *Δrpi* was transformed with RuBiForge constructs or *R*.*rubrum* RuBisCO cloned into NP-11-64 (Prywes *et al*., 2025) and its active-site lysine mutant K191A (referred to as K191A_WT). Single colonies of cells carrying respective constructs under control of a lac-operator in the phosphoribulokinase containing NP-11-64 vector were picked for overnight cultures in LB-media. Fresh LB-media cultures were inoculated with the overnight cultures and grown at 37 °C until OD_600_ between 0.2 and 0.6. These were used to inoculate M9-minimal media supplemented with glycerol, thiamin, chloramphenicol, and 15.6 µM IPTG to an OD_600_ of 0.01. Growth was monitored in 96-well plates containing 150 µL of culture layered with 30 µL of light mineral oil to avoid evaporation. Cells were shaken continuously and OD_639_ was recorded every 15 minutes.

### Crystallization and structure determination

Crystallization screens of RuBiForge04 were set up using the sitting-drop vapor diffusion method with a Phoenix pipetting robot (Art Robbins Instruments) and commercially available sparse-matrix screens (JCSG+, NeXtal) in 96-well sitting-drop plates (3-drop Intelli-Plates, Art Robbins Instruments). Protein and reservoir solutions were mixed in ratios of 1:1, 2:1, and 1:2. The protein concentration was 9 mg mL^−1^. Crystals were grown at 293 K, and diffracting crystals were obtained after 7 days in 0.2 M lithium sulfate, 0.1 M Tris pH 8.5, and 40 % PEG-400. Crystals were mounted using cryo-loops on SPINE standard bases and flash-cooled in liquid nitrogen. Diffraction data were collected at 100 K at beamline BL 14.1 with a Pilatus3 S 6M detector at the BESSY II synchrotron (Helmholtz-Zentrum Berlin). Data processing was performed using X-ray Detector Software APP3 (XDSAPP3) with XDS (Krug *et al*., 2012), and data quality was assessed using phenix.xtriage(Adams *et al*., 2010). Phases were solved by molecular replacement using the Boltz-2 prediction as a search model with Phaser (McCoy *et al*., 2007). The resulting model was manually rebuilt using Coot and refined with phenix.refine in an iterative process

## Acknowledgments

This work was supported with funds from Bosch-Forschungsstiftung im Stifterverband. We gratefully acknowledge the Elite Network of Bavaria and its study program Biological Physics. For structure determination we acknowledge financial support and allocation of synchrotron beamtime by Helmholtz-Zentrum Berlin at BESSY and thank the beamline staff for support. We acknowledge the scientific support and HPC resources provided by the Erlangen National High Performance Computing Center (NHR@FAU) of the Friedrich-Alexander-Universität Erlangen-Nürnberg. Further, we thank Mark Kriegel for discussions and support with structure determination.

## Supplementary Information

### Generation of nature-like RuBisCO proteins with ProtGPT2

**Figure S1:**
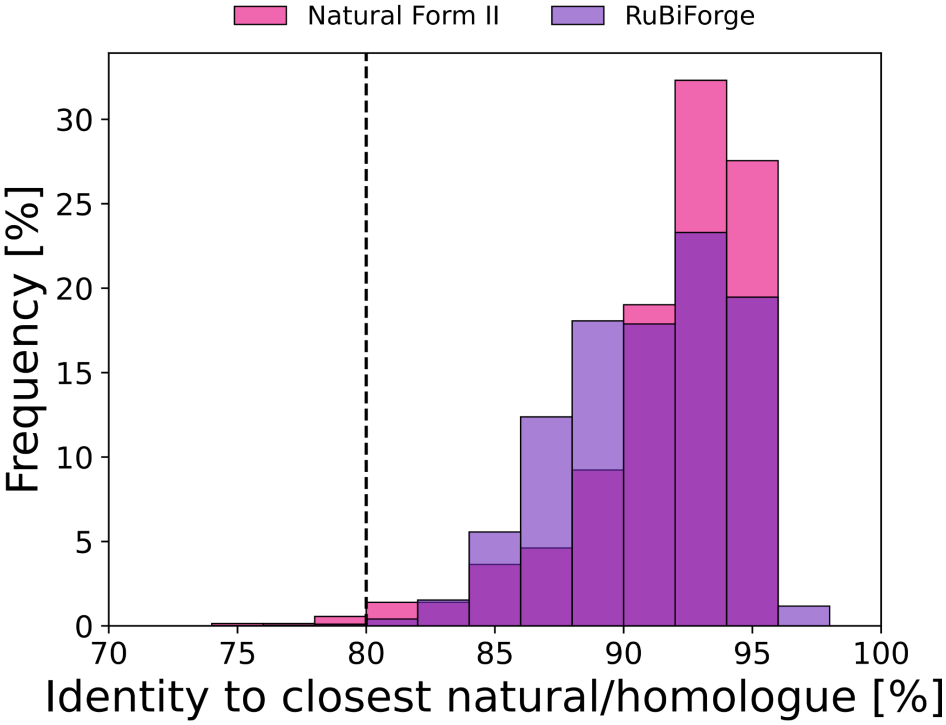
Sequence identity plot of RuBiForge designs (purple) as well as natural form II sequences (pink) to the closest natural sequence or homologue, respectively, using NR February 2024.

**Figure S2:**
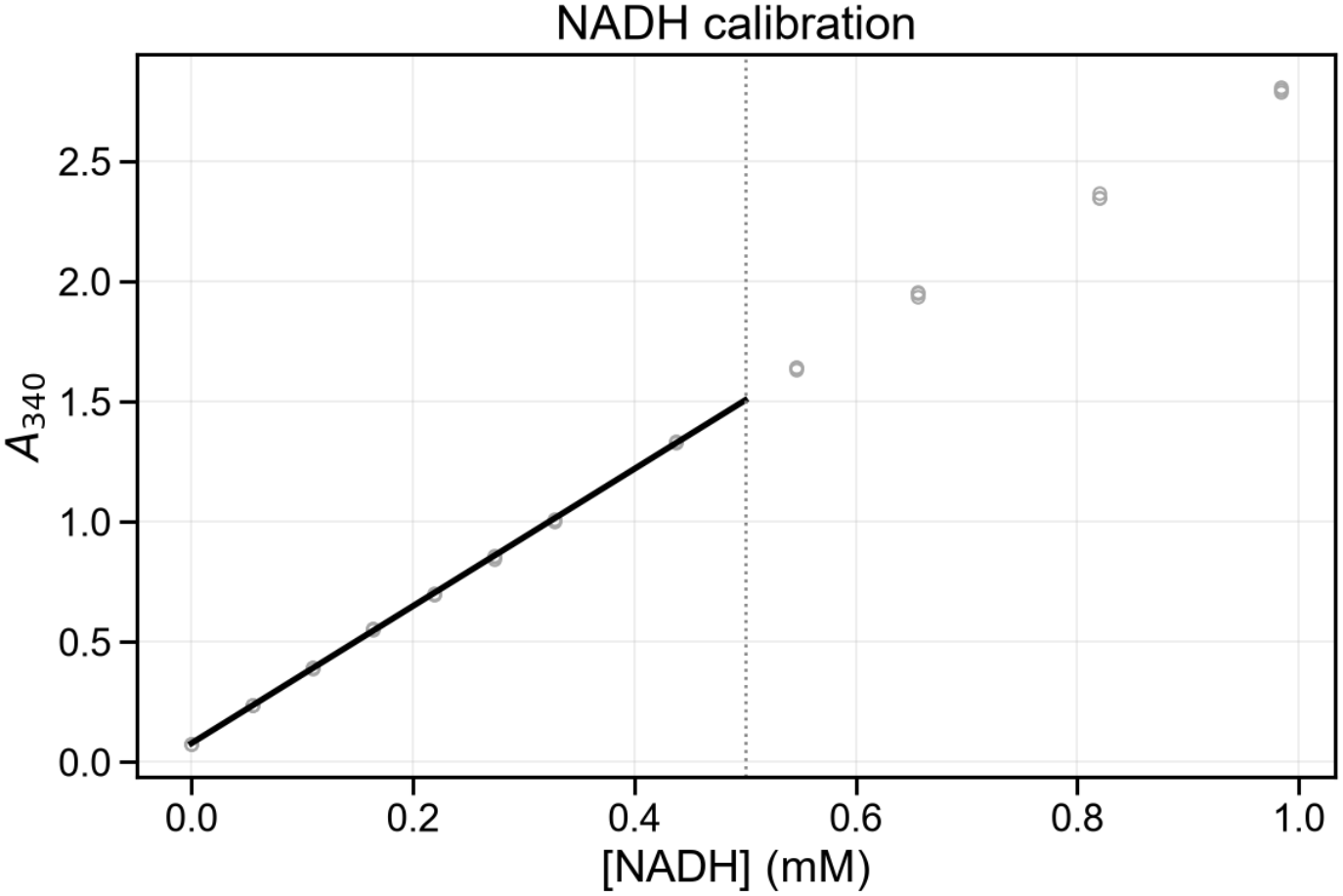
NADH calibration curve for plate reader assays. Different NADH dilutions were measured at 150 µL total volume in a 96-wellplate. The concentration of the stock solution was confirmed by absorbance at 340 nm in a 1 cm pathlength cuvette.

**Figure S3:**
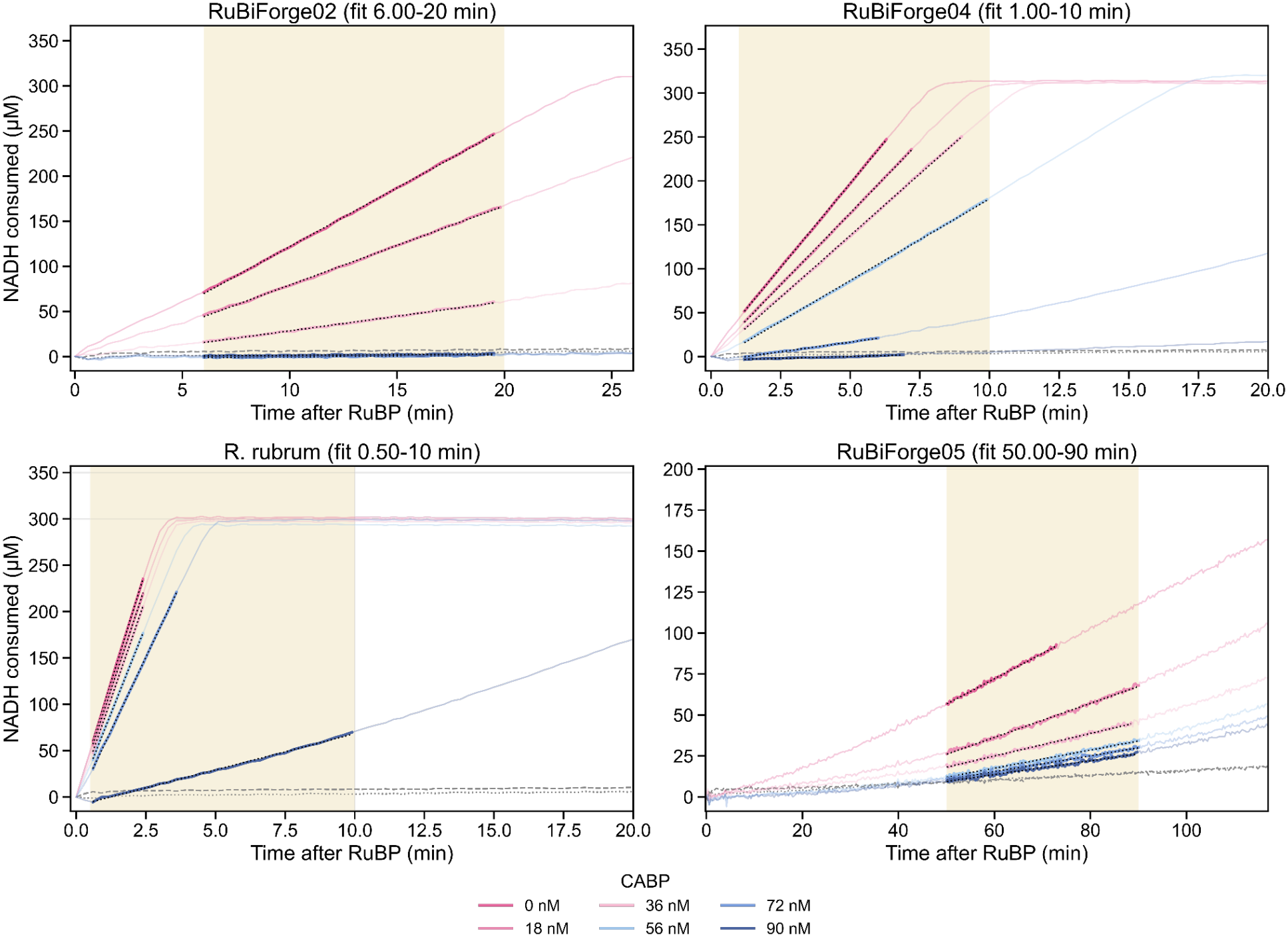
CABP titration of RuBiForge constructs compared to *R*.*rubrum* RuBisCO. NADH consumption is observed over time upon addition of 0-90nM CABP. Areas used for fitting are shaded.

**Figure S4:**
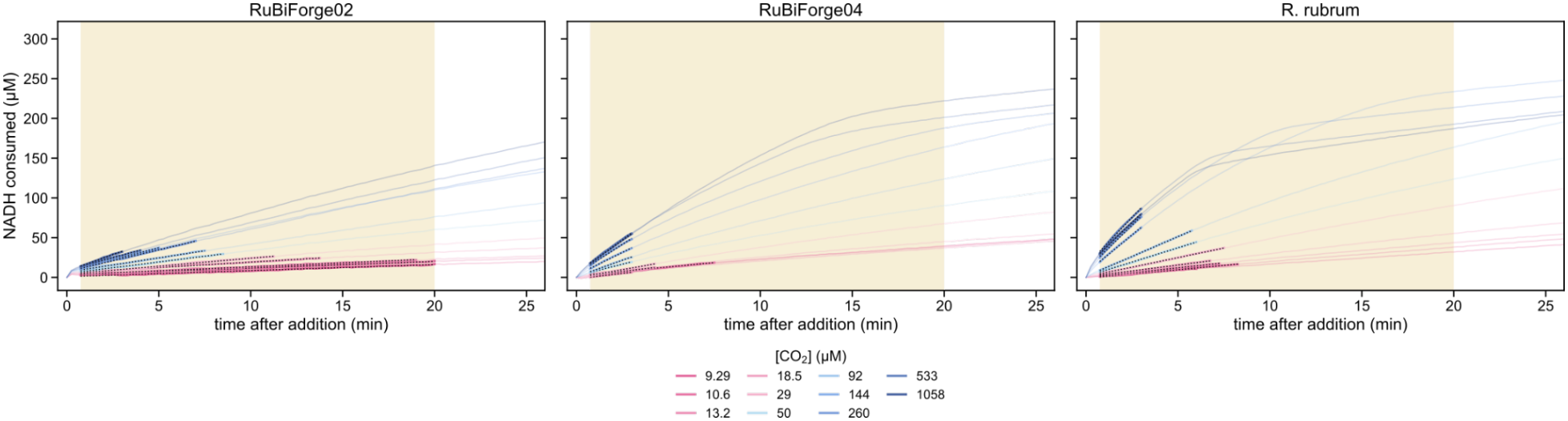
CO_2_ titrations of RuBiForge constructs are in the same range as for *R*.*rubrum* RuBisCO. NADH consumption is observed over time with NaHCO_3_ concentrations of 0.0625-50 mM. CO_2_ (aq) concentrations are calculated via the Henderson-Hasselbalch equation. A pK_a,1_ of 6.25 for HCO_3_^−^ at 30 °C was utilized (Schulz *et al*., 2022). Areas used for fitting are shaded.

**Figure S5:**
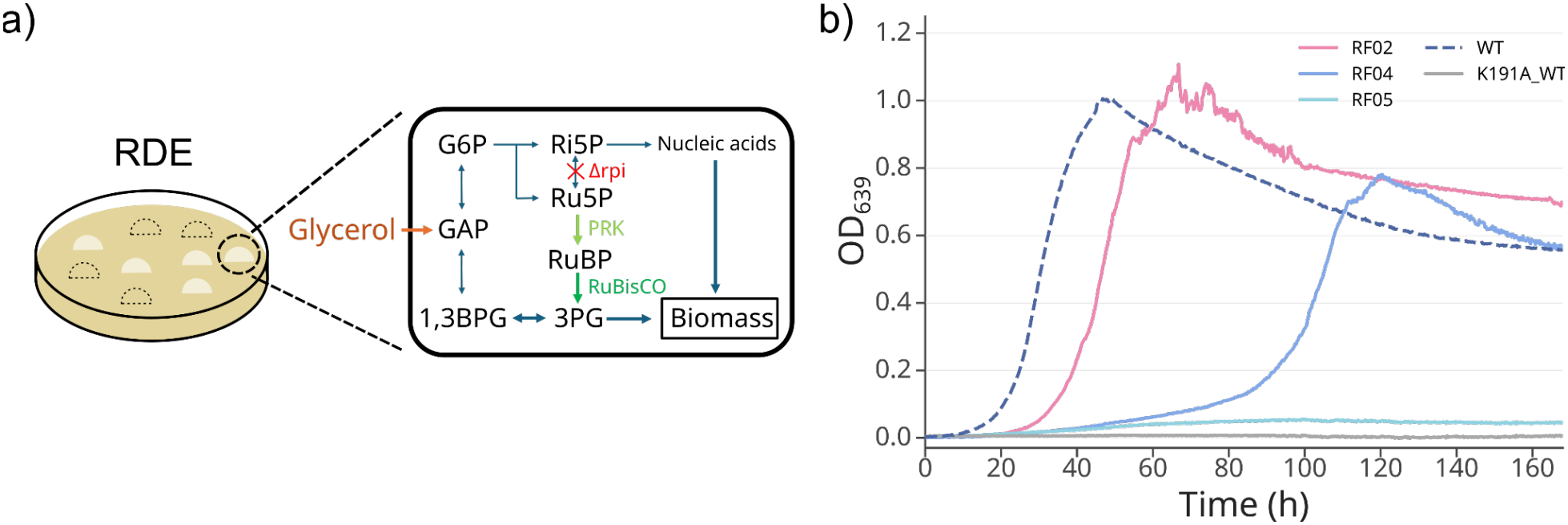
Complementation of *Δrpi* with RuBiForge constructs. a) Schematic of the growth assay using RuBisCO-dependent *E*.*coli* (RDE). b) Growth curves of RDE transformed with RuBiForge02 (RF02), RuBiForge04 (RF04), RuBiForge05 (RF05), *R*.*rubrum* RuBisCO (WT) as positive control, and its active site mutant (K191A_WT) as negative control.

**Table S1:** Sequences and sequence identities to closest natural homologues of RuBiForge constructs.

| Design | Sequence | Identity to closest homologue |
|---|---|---|
| RuBiForge01 | MDQSSRYADLSLSEAELIAGGRHILCAYRMKPKAGFGYLEAAAHFAAESSTGTNVEVCTTDDFTRGVDALVYRADEASEEVRIAYPLDLFDRNMIDGKMMMVSFLTLSIGNNQGMGDVEYAKMVDFWVPPEVIRQFDGPATNIEELWRILGRPVKDGGYIAGTIIKPKLGLRPEPFAKAAYQFWLGGDFIKNDEPQGNQVFCPMKKVIPLVADSMRRAMDETGQAKLFSANITADDHAEMIARGEFILETFGPDADKVAFLVDGYVGGPGMITTARRNFPRQYLHYHRAGHGAVTSPSSKRGYTAFVLAKMARLQGASGIHVGTMGYGKMEGEKDDRDICYMLERDECQGPVYFQKWNGMKPTTPIISGGMNALRLPGFFANLGHANVINTAGGGSYGHLDGPAAGARSLRQAHDCWAAGADPVEWARTHREFARAFESFPKDADAIFPGWRERLGAAA | 85.3 % |
| RuBiForge02 | MDQSSRYANLALKEEDLIAGGEHVLCAYIMKPKAGHGFVETAAHFAAESSTGTNVEVSTTDDFTRGVDALVYEVDEAKELMKIAYPLELFDRNIIDGRAMLASFLTLTIGNNQGMGDVEYAKMHDFYVPPTYLRLFDGPACTIKDLWRVLGRPVENGGMIVGTIIKPKLGLRPQPFADACYQFWLGGDFIKNDEPQGNQVFAPLKETIRLVADAMKRAQDETGQPKLFSANITADDPAEMIARGEYILETFGENASHVAFLVDGYVAGATAVTTARRTFPNQFLHYHRAGHGAVTSPQSKRGYTAFVHCKMARLLGASGIHTGTMGFGKMEGEAADKNIAYMLERDAAEGPHYAQEWLGMKATTPIISGGMNALRLPGFFDNLGHSNVIQTSGGGAFGHLDGPVAGARSLRQAYEAWEAGIDLVDYAREHRELARAFESFPGDADRLYPDWRQRLRIAA | 85.0 % |
| RuBiForge03 | MDQSARYSDLSLKEEDLIAAGKHMLVAYTMEPAAGHGYLATAAHFAAESSTGTNVEVSTTDDFTKGVDALVYEIDEAKGLMKIAYPIDLFDRNITDGRAMLASFLTLAIGNNQGMGDVKNAQMQDFYVPPAMLRLFDGPSMNIQDMWKLLGRDYKNGGYIAGTIIKPKLGLRPEPFAEAAYQFWLGGDFIKNDEPQGNQVFCPMKKVIPLVVDAMKRAQDETGQAKLFSANITADDHHEMCYRADYILETFGPDADKVAFLVDGYVGGPGMVTTARRNFSNQFIHYHRAGHGAVTSPSSKRGYTAFVLAKMSRLQGASGIHVGTMGYGKMEGDKDDKIICYMIERDECQGPVYFQKWDGIKATTPIISGGMNALRLPGFFANLGHANVINTAGGGSYGHLDSPAAGAISLRQAYECWKEGADPIEWAKEHKEFARAFESFPKDADKLFPGWRDQLGAAK | 85.6 % |
| RuBiForge04 | MDQSKRYADLSLKEAELIAGGKHVLVAYIMRPKAGHGYLETAAHFAAESSTGTNVEVSTTDDFTRGVDALVYEIDPANELMKIAYPVDLFDRNITDGRAMIVSFLTLAIGNNQGMGDVEYAKMHDFYVPRQYLRLFDGPAKNIADMWRVLGRPQENGGMIVGTIIKPKLGLRPEPFASACYQFWLGGDFIKNDEPQGNQVFAPLRKTIPLVADAMRRAMDDTGQAKLFSANITADSADEMIARGEYVLETFGENASHVAFLVDGYVGGPTAVTTCRRYFPNQFLHYHRAGHGAVTSPQSKRGYTAFVHCKMSRLQGASGIHTGTMGYGKMEGDKDDRVIAFMLERDVADGPYFRQDWCGMKATTPIISGGMNALRLPGFFDNLGHSNVIQTSGGGAFGHLDGAAAGARSLRQAHDCWAAGVDALEYAKSHRELARAFESFQADADKIYPGWREKLQIHR | 83.7 % |
| RuBiForge05 | MDQSSRYANLALKEDDLIAGGKHVLCAYIMKPKAGFGNFVETAAHFAAESSTGTNVEVSTTDDFTRGVDALVYEIDEAKELMKIAYPLDLFDRNITDGRAMLASFLTLTIGNNQGMGDIEYAKMHDFYVPPAYLKLFDGPAMNIADMWRVLGRDVTDGGMVVGTIIKPKLGLRPELFAQACYDFWLGGDFIKNDEPQGNQVFAPLKETIRLVADAMKRAQDETGEAKLFSANITADDPAEMIARGEYILETFGENANHVAFLVDGYVAGPTAITTARRNFPSQYLHYHRAGHGAVTSPQSKRGYTAFVHCKMARLLGASGIHTGTMGYGKMEGDKDEKIVAYMLERDEAEGPYFKQEWGGMKATTPIISGGMNALRLPGFFDNLGHSNVIQTSGGGAFGHVDGGAAGAISLRQAHEAWMAGIDLIEYAKDHKELARAFESFPADADKFYPGWRDRLNIAA | 84.3 % |

**Table S2:** Crystallographic data collection and refinement statistics for RuBiForge04.

| Data collection |  |
|---|---|
| Wavelength | 0.9184 |
| Resolution range | 48.97 - 3.1 (3.17 - 3.1) |
| Space group | P 63 2 2 |
| Unit cell | 169.65 169.65 376.57 90 90 120 |
| Total reflections | 2338595 (160968) |
| Unique reflections | 58862 (3824) |
| Multiplicity | 39.7 (42.1) |
| Completeness (%) | 99.86 (99.69) |
| Mean I/sigma(I) | 7.79 (0.72) |
| Wilson B-factor | 76.51 |
| R-merge | 0.7562 (6) |
| R-meas | 0.7657 (6.071) |
| R-pim | 0.1197 (0.9254) |
| CC1/2 | 0.993 (0.32) |
| CC* | 0.998 (0.696) |
| Refinement |  |
| Reflections used in refinement | 58792 (3816) |
| Reflections used for R-free | 2141 (138) |
| R-work | 0.2286 (0.3572) |
| R-free | 0.2543 (0.3850) |
| Number of non-hydrogen atoms | 10184 |
| Protein residues | 1313 |
| RMS(bonds) | 0.002 |
| RMS(angles) | 0.57 |
| Ramachandran favored (%) | 95.52 |
| Ramachandran allowed (%) | 4.4 |
| Ramachandran outliers (%) | 0.08 |
| Rotamer outliers (%) | 0 |
| Clashscore | 1.1 |
| Average B-factor | 79.65 |

